# Sleep dynamically switches local information processing at human multimodal cortical crossroads

**DOI:** 10.64898/2026.12.20.775649

**Authors:** Kiyohide Usami, Masao Matsuhashi, Akihiro Shimotake, Takuro Nakae, Katsuya Kobayashi, Jumpei Togawa, Takefumi Hitomi, Rei Hashimoto, Tomohiro Takenaka, Masahiro Sawada, Takayuki Kikuchi, Takeharu Kunieda, Takuya Hayashi, Yoshiki Arakawa, Akio Ikeda, Miki Nagao, Riki Matsumoto

## Abstract

During sleep, the human brain transitions across states of consciousness, yet how it regulates cortical hubs integrating perception, cognition, and action remains unknown. Recording intracranial EEG (611 gray-matter electrodes, 11 patients) during auditory, somatosensory, and visual picture-naming tasks, we mapped overlapping high-gamma topography to identify individualized "Information Crossroads" (ICs). Tracking local bidirectional high-gamma transfer entropy alongside sleep physiology revealed state-dependent switching across sleep stages. During wakefulness, ICs exhibited higher bidirectional transfer entropy than non-IC sites. During slow-wave sleep (N3), ICs showed surging delta power and reduced transfer entropy relative to wakefulness, yet retained hub dominance alongside preserved delta-gamma phase-amplitude coupling. Conversely, REM sleep dissolved this functional hierarchy, elevating transfer entropy across both IC and non-IC sites. Thus, human sleep dynamically switches multimodal hub modes—actively gating cross-modal integration during deep sleep while releasing hierarchical constraints during REM sleep.

## INTRODUCTION

One of the unresolved questions in sleep neuroscience is how multimodal waking information shapes neural activity during sleep. Slow waves are a defining neurophysiological feature of non-REM sleep and occur locally^1^, mainly in the delta band (1–4 Hz). Previous reports demonstrated that, in cortical regions engaged by motor tasks during wakefulness, non-REM slow-wave power is modulated by task load.^2–4^ Based on these findings, slow waves have been proposed to consolidate experience through synaptic potentiation by repeated hypersynchronized neuronal firing at the up-state^5^ and remaining quiescent at the down-state, or to reflect a homeostatic recovery process.^6^ However, how local sleep modulation governs multimodal information flows within cortical networks, distinct from quantity-dependent flows in a single modality, has yet to be elucidated. Furthermore, sleep-stage-dependent recalibration of information is another enigma. The distinct phenomenology of slow-wave sleep and REM sleep, generally linked to diminished consciousness and dreaming, respectively, may be explained by their specialized information-processing mechanisms.

We hypothesized that cortical regions engaged across multiple independent tasks act as information crossroads (ICs), where orthogonally multimodal neural activity converges and imposes a high information-processing load during wakefulness. We further predicted that these regions would exhibit greater information traffic during wakefulness, as well as stronger local modulation of information flow and slow-wave activity during sleep. Multisensory convergence has been reported at the temporoparietal junction across different modalities.^7,8^ Such regions of interest could be termed “crossroads” that serve as sites of information integration and support higher-order functions. Conversely, lower-order primary sensory and motor areas would focus on more straightforward perceptual and executive processes. We believe that clarifying sleep-related differences in traffic modulation across the functional hierarchy of higher- and lower-order areas will help us better understand the finely tuned information processing in humans.

To test this hypothesis, we identified information crossroads based on task-evoked high-gamma activation in patients undergoing intracranial EEG, and examined local transfer entropy, delta power modulation, and phase-amplitude coupling during wakefulness, slow-wave sleep, and REM sleep.

## RESULTS

Eleven patients were eligible for inclusion (**Table S1**). **Figure 1** summarizes the overall study design. For each task (auditory stimulation, somatosensory stimulation, and visual picture naming), electrodes showing significant activation based on high-gamma activity (HGA; 70–150 Hz) as a proxy for neuronal firing^9,10^ were identified within 10–750 ms after stimulus onset. Significant activation was assessed using a cluster-based non-parametric permutation test.^11^

**Figure 1.**
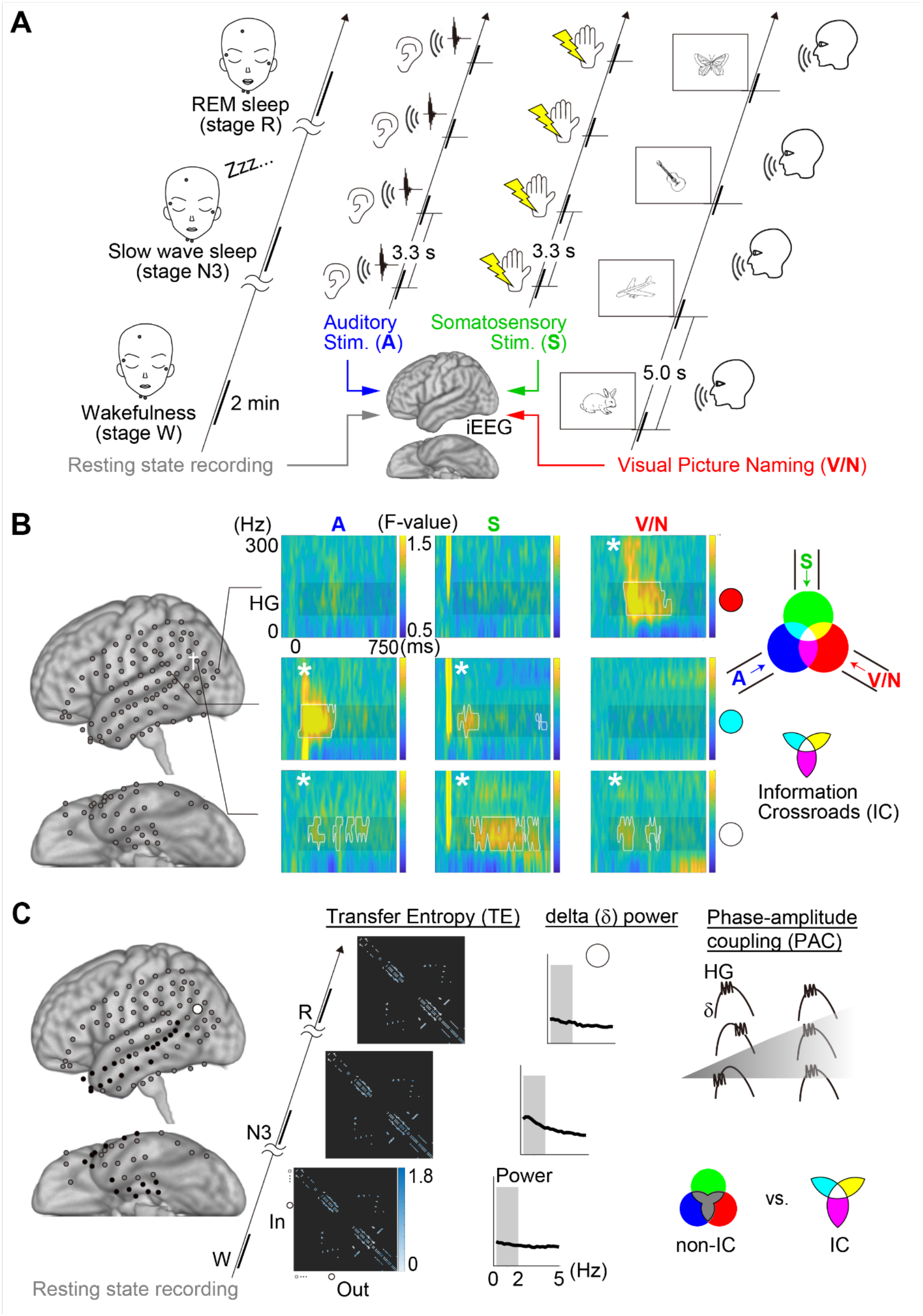
Overview of the study design. (**A**) Sleep-staged overnight resting-state EEG recording, auditory stimulation (A), somatosensory stimulation (S), and visual picture naming (V/N) were independently performed on different days, all of which were recorded in intracranial EEG. Analysis windows are shown as black lines next to the arrows in each task. (**B**) Each electrode was classified according to its pattern of activation across tasks. If a significant cluster of activation (yellowish colors) is observed in high-gamma activity (HG: 70–150 Hz) within +10 and +750 ms (shaded rectangles), the electrode was considered to show activation by the corresponding task (asterisk). Note that in this representative patient (Pt. #1), the electrode in the angular gyrus (†) shows activation by all three tasks, which becomes colored in white. The color coding was defined by RGB balance (right). An electrode showing two or three task activations is an “information crossroads (IC).” The electrodes were mapped to MNI standard space. (**C**) In this patient, the electrodes in black were excluded from further analyses because they were clinically in seizure onset zones (SOZ) or irritative zones, which exhibited occasional or frequent interictal epileptiform discharges (IEDs) (> 1/min). The underlined three indices were used for comparisons between non-IC and IC electrodes and across vigilance states. For TE, only short-range (< 15 mm) transfer entropy of HG were analyzed. A, auditory stimulation; iEEG, intracranial electroencephalography; PAC, phase–amplitude coupling; S, somatosensory stimulation; TE, transfer entropy; V/N, visual picture naming.

Next, excluding electrodes where interictal epileptiform discharges (IEDs) frequently or occasional occur (> 1/min) and epileptic seizure start (seizure onset zone), three indices were analyzed: (1) resting-state inbound/outbound short-range transfer entropy (TE) of HGA (< 15 mm) as effective connectivity; (2) low-frequency EEG delta (δ) power (0.2–2 Hz) during sleep (stage N3 [N3] and stage R [R]) compared with wakefulness (stage W [W]); and (3) phase-amplitude coupling (PAC)^12,13^ between the phase of the low-frequency EEG and the amplitude of HGA, analyzed for each electrode as a function of the number of activated tasks (0 and 1, or 2 and 3). An electrode that showed significant activation in multiple tasks (2 and 3) was defined as an information crossroads (IC). We used the term “crossroads” because the tasks were performed independently on different days rather than simultaneously, and activation timing was not required to be the same.

These three indices (TE, δ power, and PAC) were analyzed because our focus was traffic modulation, namely, how information is exchanged and possibly consolidated, supposedly via slow waves consisting of up-states and down-states across sleep stages. Differences between non-IC and IC and changes across vigilance states were analyzed.

### The IC location

The IC and non-IC locations were mapped in standard Montreal Neurological Institute (MNI) space, as shown in **Figure 2**. With seizure onset zones and irritative zones excluded (**Figure S1**), 89 out of the 611 validated electrodes were classified as IC (**Figure S2**). IC electrodes were not confined to the temporoparietal area, although approximately 40% were activated across the three tasks, including electrodes in the supramarginal gyrus and angular gyrus (**Figure S3**).

**Figure 2.**
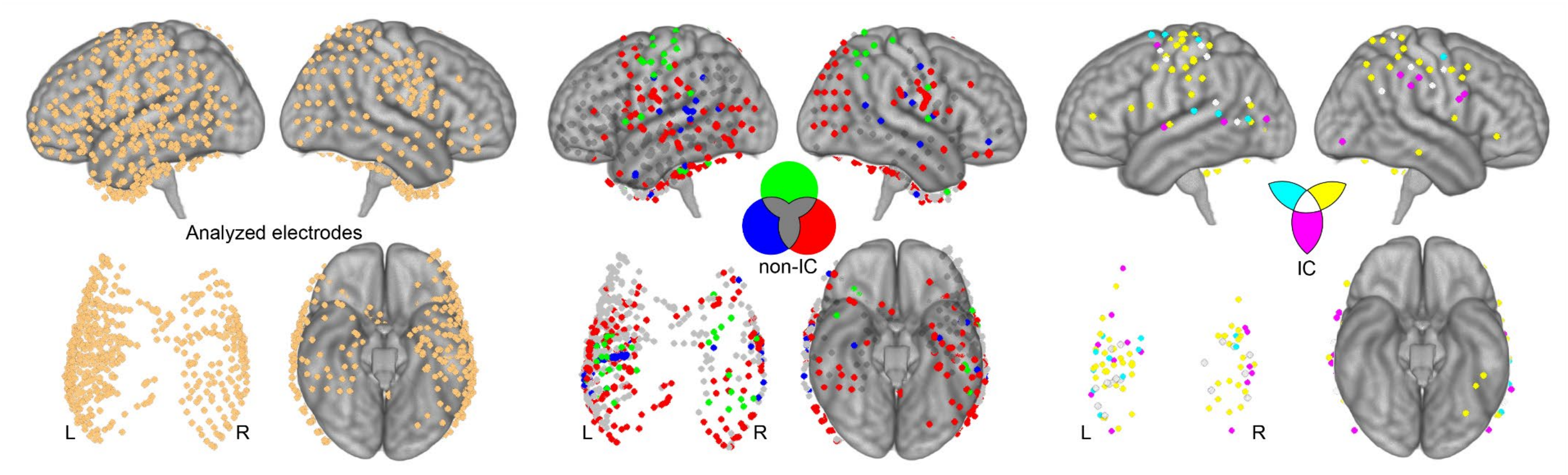
Electrode locations. In the left subfigures, 611 recording electrodes across 11 patients were depicted in a MNI standard brain. Of them, 240 electrodes were activated by one task (middle), and 89 were activated by multiple tasks (defined as IC) (right). The dorsal view of the brain in each subfigure (lower left) was made transparent so that SEEG electrodes are visible.

### Transfer entropy (TE) is modulated by sleep stage and multimodality

To examine information exchange, inbound and outbound TE between each electrode and nearby electrodes within 15 mm were analyzed. Regardless of sleep stage and electrode group (non-IC or IC), direction of TE did not show any difference (**Table S2**). Resting-state TE was greater in the IC than in the non-IC during wakefulness (W) for both inbound and outbound measures (inbound: *β_obs_* = 0.2024, *F_obs_* = 31.9354, *p_perm_* = 0, *q_FDR_* = 0, outbound: *β_obs_* = 0.1800, *F_obs_* = 34.1411, *p_perm_* = 0, *q_FDR_* = 0). *β_obs_* indicate the observed fixed-effect coefficients in a linear mixed-effects model (LMM), with *F_obs_* being the observed *F* statistic. *p_perm_* indicates the empirical *p-*value obtained from 5,000 permutations, and *q_FDR_* represents the FDR-corrected *p_perm_* value) (**Figure 3A**), reflecting a more bidirectional exchange of information between the IC and nearby areas. During N3 sleep, the TE difference diminished (inbound: *β_obs_* = 0.0741, *F_obs_* = 6.6551, *p_perm_* = 0.0101, *q_FDR_* = 0.0202, outbound: *β_obs_* = 0.0564, *F_obs_* = 5.1180, *p_perm_* = 0.0378, *q_FDR_* = 0.0567), and the significant difference disappeared during R (inbound: *β_obs_* = 0.0234, *F_obs_* = 0.2474, *p_perm_* = 0.6248, *q_FDR_* = 0.7390, outbound: *β_obs_* = 0.0143, *F_obs_* = 0.1205, *p_perm_* = 0.7390, *q_FDR_* =0.7390).

**Figure 3.**
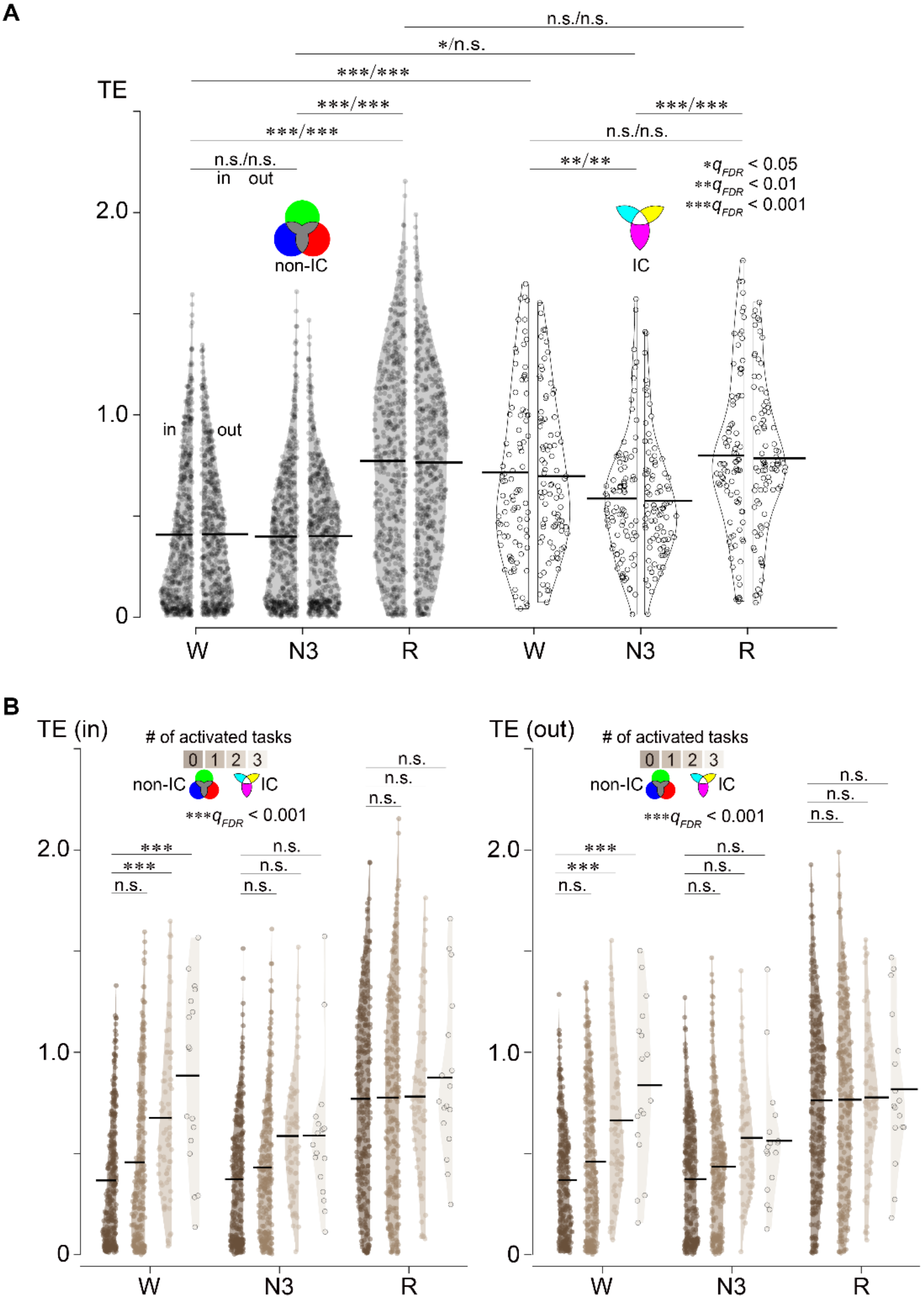
Local TE modulated by sleep and multimodality. (**A**) Dynamic change of local TE across sleep stages. No significant differences were observed between incoming (in) and outgoing (out) TE within any condition or sleep stage. Regardless of inbound (left violin plot^14^ in each vigilance state. W: wakefulness; N3: slow wave sleep, stage N3; R: REM sleep, stage R) or outbound (out; right violin plot), note that TE was higher at IC electrodes during W. Across sleep stages, TE dynamically changed, i.e., decreased in slow wave sleep, still higher for inbound at IC. However, in REM sleep, the TE (larger than during wakefulness) difference between IC statuses disappeared. (**B**) Transfer entropy (TE) dependent on the number of activated tasks. n.s., not significant; *q_FDR_*, false-discovery-rate-adjusted *q* value; TE, transfer entropy.

Comparisons among the three vigilance states (W vs. N3, N3 vs. R, and W vs. R) showed no difference at non-IC, but a decrease in TE during N3 at IC (W vs. N3. inbound: *β_obs_* = −0.1289, *F_obs_* = 9.1359, *p_perm_* = 0.0026, *q_FDR_* = 0.0039, outbound: *β_obs_* = −0.1220, *F_obs_* = 11.0356, *p_perm_* = 0.0006, *q_FDR_* = 0.0010) and surges during R compared with N3 regardless of electrode groups (N3 vs. R at non-IC. inbound: *β_obs_* = 0.3739, *F_obs_* = 271.1489, *p_perm_* = 0, *q_FDR_* = 0. outbound: *β_obs_* = 0.3652, *F_obs_* = 308.3180, *p_perm_* = 0, *q_FDR_* = 0. N3 vs. R at IC. inbound: *β_obs_* = 0.2122, *F_obs_* = 18.2464, *p_perm_* = 0, *q_FDR_* = 0. outbound: *β_obs_* = 0.2103, *F_obs_* = 22.5909, *p_perm_* = 0, *q_FDR_* = 0.). A full list of the statistical tests for TE is shown in **Table S3**.

Further sensitivity analysis revealed that TE was dependent on the number of activated tasks, particularly during W (**Figure 3B**; **Table S4** for statistical details). Further, the main results remained unchanged when TE was computed using the past state 40 ms prior rather than 10 ms prior (**Figure S4**; **Table S5** for statistical results).

### δ power increases more in information crossroads during sleep

Because the information load consisting of multiple modalities at each electrode during wakefulness may affect slow-wave power during sleep, the local relative δ power increase (0.2–2 Hz) was compared with W. The power increase during N3 was greater in IC than in non-IC (*β_obs_* = 0.0984, *F_obs_* = 10.9472, *p_perm_* = 0.0018, *q_FDR_* = 0.0036), as well as in R (*β_obs_* = 0.1277, *F_obs_* = 19.2462, *p_perm_* = 0, *q_FDR_* = 0) (**Figure 4A, Table S6**). During N3, if the mean of the increased power was converted to absolute amplitude, it corresponded to +157% vs. +188%, implying a ∼31-percentage-point δ amplitude increase in the IC compared with the non-IC.

**Figure 4.**
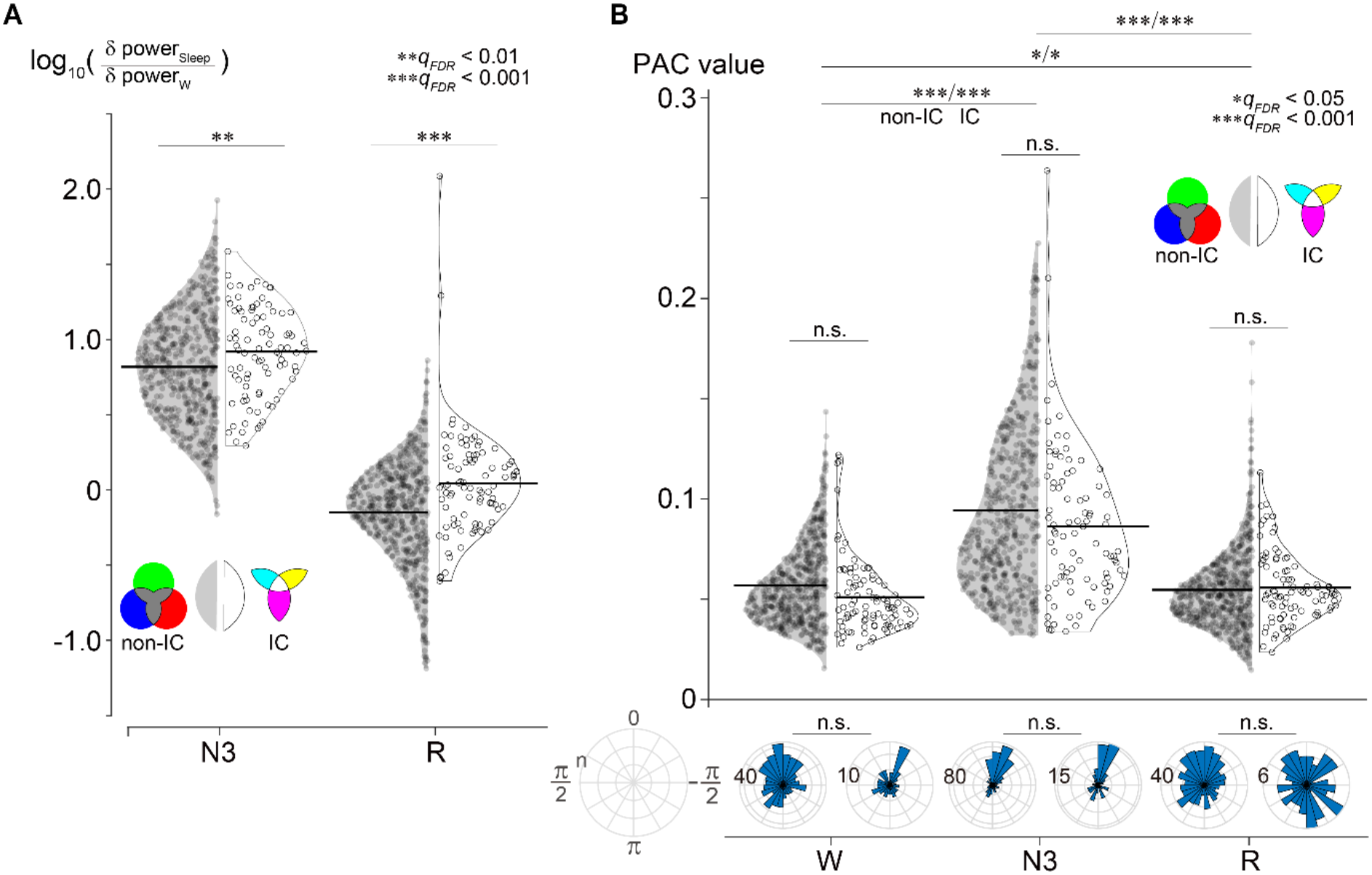
Dynamic change of sleep physiologies across sleep stages. (**A**) Delta (δ) power modulation by sleep. During both N3 and R, relative δ power increase compared to wakefulness at each electrode was greater in IC than non-IC. (**B**) Phase–amplitude coupling (PAC) modulation by sleep. Note that during slow wave sleep, δ phases converge around 0 radians, near the positive peak of the slow wave, and PAC values increase, regardless of IC or non-IC. The polar plot shows the distribution of the phase. The radial axis represents the data count (the written number (n) indicates the data count corresponding to each circle). FDR, false discovery rate; n.s., not significant; PAC, phase–amplitude coupling.

### PAC shows common modulation across cerebral cortices

To further investigate the relationship between δ power and the underlying neuronal activities, a representative pair of δ phase (4 bins in 0.2–2 Hz) and high-gamma (HG) amplitude (5 bins in 70–150 Hz) was selected for each electrode. The pair showing the highest PAC value among the 4 x 5 bins was used for further analysis. Across three sleep stages, PAC values were not different between at IC and at non-IC (W: *β_obs_* = −0.0050, *F_obs_* = 5.1976, *p_perm_* = 0.0206, *q_FDR_* = 0.0618, N3: *β_obs_* = −0.0087, *F_obs_* = 3.9126, *p_perm_* = 0.0444, *q_FDR_* = 0.0666, R: *β_obs_* = −0.0014, *F_obs_* = 0.4569, *p_perm_* = 0.5238, *q_FDR_* = 0.5238) (**Figure 4B**). In both IC and non-IC, PAC was highest during N3 across sleep stages (*q_FDR_* = 0, for all comparisons between W vs. N3 or N3 vs. R, regardless of IC status. See **Table S7**). When the corresponding δ phase distributions at IC were compared with those at non-IC, no significant difference was observed across sleep stages (**Table S8**). Regardless of IC status, the phases approached 0 radians during N3.

## DISCUSSION

During wakefulness, ICs exhibited higher bidirectional short-range transfer entropy than non-IC sites. During sleep, this difference narrowed; at N3, total traffic decreased in ICs. During R, transfer entropy increased across both IC and non-IC sites. The IC/non-IC hierarchy was no longer evident during REM sleep. Although ICs were defined solely by overlap in qualitatively independent task-evoked activation, they were frequently located near the temporoparietal junction, with interindividual variability.

Elevated bidirectional TE during wakefulness suggests that these regions may function as hub-like nodes within a higher-order hierarchy of local information flow. Aligning with theoretical frameworks of consciousness (such as Integrated Information Theory),^15,16^ the IC nodes meet the requirement of causal information integration for conscious experience. The reduction in traffic observed during deep sleep (N3) would be consistent with the fact that decreased information integration leads to decreased consciousness.^16–19^ Conversely, REM sleep showed a disruption in the hierarchy of brain regions that should be present during physiological arousal. This may provide a network-level correlate of altered information integration across the cortex underlying the distinctive phenomenology of dreams experienced during REM sleep.^20^

In the δ wave analysis, which characterizes non-REM sleep, ICs showed a greater enhancement during N3. In both ICs and non-ICs, the HG tended to couple with the positive peak of δ wave during N3, forming an up-state, which is in line with previous studies.^13,21–24^ The coupling is reportedly associated with memory consolidation via long-term potentiation.^25^ ICs and non-ICs also showed δ-phase differences during wakefulness. The synaptic homeostasis hypothesis (SHY)^6^ suggests that a slow wave is generated at a hub that connects local and remote areas where information converges and synapses are overloaded. This hypothesis is partially consistent with our results, which showed enhanced δ power in the ICs. Furthermore, our findings extend previous evidence for task-related local slow waves by suggesting that local slow-wave modulation can reflect both task-specific cortical engagement and multimodal convergence-related information load as experienced in our daily life. Given that ICs showed enhanced δ power with an increase of PAC, synapses within these ICs may be preferentially involved in memory consolidation. Although we did not evaluate behavioral post-sleep task performance (as our study design, which relied on passive tasks, inherently precluded such assessments), it is tempting to speculate that a trade-off exists between local memory consolidation and breakdown of causal connectivity between nearby cortical regions—a process leading to the loss of consciousness during slow-wave sleep, as if Information Crossroads (ICs) require “Isolation for Consolidation (‘IC’).”

We defined ICs without considering the hubness of a node. However, the intersection was defined by three independent tasks performed on different days. Our results suggest that the distinctive load during wakefulness—which dictates effective connectivity modulation and the delta-power increase during slow-wave sleep—can be inferred via the cumulative local overlap of activation across independent tasks, bypassing the need for complex network metrics. It would be intriguing to analyze how the indices are modulated when employing four or more orthogonal modalities—including internal states such as affect and self-referential processing—beyond the three tasks used here to identify more complex information crossroads. In addition, the intervention to the information crossroads using electrical stimulation or transcranial magnetic stimulation during sleep and how they affect the behavioral performance or the state of consciousness will help elucidate the principle of information integration in human brain.

Several additional limitations of this study warrant mention. First, although our data were analyzed based on meticulous exclusion of pathological activities (IEDs > 1/min and SOZ), in 9 of 11 patients, the implantation site or SOZ with irritative zones involved the temporal lobe because we recruited patients who performed a visual picture-naming task that is mandatory for presurgical investigation. This spatial bias in electrode coverage prevented us from comparing ICs in healthy cortices with those in pathological cortices. Further investigations after unbiased accumulation of patients are warranted to assess the possibility of atypical development of ICs and disordered TE, slow-wave, and PAC modulation across sleep in epilepsy and the other neurological or psychiatric diseases. The present study should be used as a baseline framework to address the pathological effective connectivity and impaired sleep physiology. Second, we did not clarify whether the calculated indices would change across sleep stages from night to the next morning. Lastly, HG served as a proxy for neuronal firing in this study and was used to observe activity directly beneath the electrode. The caveat is that the HG generator may have been located at a slightly different location,^9^ and TE may reflect flows at a displaced location beneath the electrode; in that case, ICs would represent three-dimensional "overpasses" (skew lines of neural traffic) rather than strictly co-localized, bona fide "crossroads." Nevertheless, the distinct sleep-stage modulation of TE between ICs and non-ICs, which is not accounted for by independent flow density, supports functional differentiation between these regions.

This study did not establish a causal relationship between the formation of information crossroads and slow-wave generation. We recruited patients with varied clinical histories spanning the second to sixth decades of life. The locations of the ICs differed across patients and included the supramarginal gyrus, the angular gyrus within the temporoparietal junction, and the precentral or postcentral gyrus. Sampling bias related to intracranial electrode implantation possibly influenced our results. However, we have observed that slow-wave dynamics preferentially engaged regions where independently activated neural processes converged, creating information crossroads that reflected the experience of each patient.

## MATERIALS AND METHODS

### Patients

The patients who underwent invasive presurgical evaluation with intracranial EEG (iEEG), including ECoG (electrocorticogram) or SEEG (stereotactic EEG), for intractable focal epilepsy between 2011–2026 were candidates for this study. We recruited 11 patients. (1) auditory stimulation, somatosensory stimulation, and visual picture naming tasks were all performed, and (2) resting-state EEG data were recorded during sleep with scalp/chin/EOG to enable sleep staging. The protocol conformed to the Declaration of Helsinki and was approved by our institute’s Ethics Committee (IRB#533). Patients provided written informed consent. Intracranial electrode placement was determined solely by clinical need.

The recording electrodes consisted of arrays of macroelectrodes (2.3 mm in diameter, an interelectrode distance of 1 cm, AD-TECH, WI) or SEEG electrodes (an interelectrode spacing of 5 mm, UNIQUE MEDICAL, Tokyo). In ECoG patients, methods for identifying the implanted electrodes and coregistration to the Montreal Neurological Institute (MNI) standard space are described elsewhere.^26^ We identified electrode locations from signal voids on the post-implantation MRI. Then, each electrode location in MNI space was defined using one of the following two approaches: (1) linearly coregistered to the preimplantation image and then nonlinearly transformed into MNI standard space (ICBM-152) with 2-mm resolution using fsl_anat (https://fsl.fmrib.ox.ac.uk/fsl/fslwiki/fsl_anat), or (2) assigned to the nearest vertex on the individual pial surface, which was produced by version 4.8.0 of the Human Connectome Project (HCP) structural pipeline, acquiring corresponding vertex on the pial surface in each patient’s MNINonLinear space. In SEEG patients, electrode locations were identified using CURRY® software (Compumedics Ltd., NC, USA) from the head CT obtained 7 days after implantation. The locations were then coregistered with a preimplantation MRI. Subsequent processing followed the approach (2) used for the ECoG patients. Anatomical labels of the electrodes in this study were confirmed by Desikan–Killiany cortical parcellation for Pt #1–8 and clinicians’ visual inspection of the post-implantation images with reference to the same parcellation for Pt #9–11.

### Task and recording

A schematic representation of the study design is shown in **Figure 1A**. To search multimodal qualitative convergence including perception, cognition, and action, three orthogonal stimulation tasks were independently performed during the daytime on different days. We confirmed that no seizures occurred during the recordings by carefully monitoring patient behavior and EEG signals.

### Auditory stimulation

Binaural tone bursts (1,000 Hz; plateau: 50 ms; rise/fall: 10 ms) were delivered through earphones at an intensity of +40 dB relative to the threshold every 3.3 s (∼0.3 Hz). Each session comprised approximately 130 trials, and three sessions were conducted.

### Somatosensory stimulation

Median nerve stimulation was applied at the contralateral wrist in the iEEG study at an intensity of +20% of the motor threshold, with a pulse width of 0.30 ms delivered every 3.3 s (∼0.3 Hz), using a constant-current stimulator (Electrical Stimulator SEN-7203). Each session comprised approximately 150 trials, and two sessions were performed. In Pt 11, SEEG was implanted bilaterally but predominantly on the right side based on presurgical evaluation. Therefore, data from left-wrist stimulation were used.

### Visual picture naming

The detailed method of this task has been described elsewhere.^27^ One hundred pictures were presented every 5 s on a computer monitor (52.5 cm [W] x 29.5 cm [H]) located 1.0 m in front of the patient. The visual angles of the stimuli ranged from 7.5°–10.6°. The stimuli consisted of black line drawings (50 living and 50 nonliving) on a white background. The patient was instructed to name the object overtly as soon as possible while sitting comfortably in bed. A total of four sessions were conducted. Given that attention to sensory input was not standardized in the other tasks, we analyzed the data regardless of whether the answer was correct or incorrect.

### Sleep EEG

At night, consecutive resting-state sleep EEG recordings were obtained using scalp electrodes. Sleep stages were defined according to the standard Rechtchaffen & Kales (R&K) sleep staging criteria.^28^ Scalp EEG at O1 or O2 (occipital electrodes), one frontal or central electrode (F3, F4, C3, C4, Fz, or Cz), and the bilateral mastoid processes were recorded during the night study in each patient, together with an electrooculogram and a chin electromyogram. When the skin incision from surgery was at or close to the above-mentioned electrodes, the electrode location was moved a few centimeters away from the original site.

EEG signals (i.e., ECoG, SEEG, and scalp EEG) and timestamps for each testing stimulus were digitally recorded and stored on a hard drive within the recording system (EEG-1100 for Pt #1–6, EEG-1200 for Pt #7–11 [EEG-1260 for sleep study in Pt10], Nihon Kohden, Tokyo, Japan). Signals were referenced to a scalp electrode placed on the skin over the mastoid process contralateral to the side of electrode implantation. They were sampled at 1000 Hz with a band-pass filter of 0.016–300 Hz in Pt #1 and #2 for all recordings and in Pt #3, #4, #5, and #6 for auditory/somatosensory stimulation and visual picture naming. All others were sampled at 2000 Hz with a band-pass filter of 0.016–600 Hz.

### Data analysis

Spectral and statistical analyses were conducted using in-house scripts in MATLAB (version 2023b; MathWorks, Natick, MA, USA).

### Selection of channels that show significant neural activation by each task

First, electrodes with systematic artifacts, extra-axial electrodes, and electrodes located in the white matter in patients with SEEG were screened out for further analysis. A common average reference (CAR) was then applied to the remaining electrodes to remove common activity and spatial biases due to varying distances from the reference electrode, and to emphasize local activity when analyzing activation and propagation. Data sampled at 2,000 Hz were resampled to 1,000 Hz (“resample” in MATLAB). The analysis window was set from 500 ms before stimulus onset to 750 ms after stimulus onset, and a short-time Fourier transform with a Hann window was performed to extract stimulus-induced spectral responses. The Fourier transform window was set to 40 ms, and the window center was shifted by 10 ms. The baseline was set at 500–10 ms before the stimulus onset. Raw intracranial data were carefully inspected, and the corresponding trial was excluded if any obvious noise, artifacts, or interictal discharges (|z| > 6 compared with the corresponding EEG file) were found within the analysis window. In the visual naming task, small artifacts from continuous eye movements can sometimes appear as changes in high-frequency activity in the temporal lobe, especially ∼200 ms at the anterior temporal pole and medial temporal lobe.^29^ Therefore, raw signals at all recording sites in the anterior temporal lobe were carefully inspected, and trials contaminated with these artifacts were also removed. Significant stimulation-induced changes (increase or decrease) in the time-frequency domain at frequencies between 70 and 150 Hz (i.e., 75, 100, 125, and 150 Hz), which is considered a proxy for neuronal firing rates, were assessed using a cluster-level nonparametric permutation test. The *F*-value in the analysis window was calculated and compared with the baseline value. An *F*-value at 10–750 ms after stimulus onset that fell within the upper or lower 2.5% of the distribution of the *F*-value was judged significant at each electrode, as in the distribution-free *F*-test. Next, in the time-frequency domain, the sum of consecutive *F*-values showing a significant increase in the upper tail, or the inverse sum of consecutive *F*-values showing a significant decrease in the lower tail, was calculated for the cluster-level statistics. In contrast, surrogate trials were prepared by randomly selecting the same number of real trials from the same EEG file, consisting of 10 s before the first stimulation timestamps and 10 s after the last stimulation timestamp, with each analysis window (−500 ∼ +750 ms at sham stimulus) that did not involve stimulus timing. Notably, similar to the original trials, the maximum or minimum cluster-level statistics were calculated based on F-values. This procedure was repeated 5,000 times, and the null distribution of the maximum/minimum cluster-level statistics was compared with that of the original cluster-level statistics at each electrode level. A *p*-value threshold was defined at < 0.05.

### Information Crossroads (IC)

To specifically focus on neuronal activation, we judged activation in the task to be significant if any cluster involving HGAs (70–150 Hz) was present within 10–750 ms after stimulus onset (**Figure 1B**). Significant clusters persisting at approximately 200 ms, considered eye-movement artifacts during the visual naming task in the anterior temporal lobe, were rejected by visual inspection. An electrode that showed two or three significant activations was called an information crossroads (IC).

### Traffic Modulation in the Information Crossroads across Sleep Stages

Three sleep stages were defined in the resting-state sleep EEG data: wakefulness (W), slow-wave sleep (N3), and REM sleep (R). Wakefulness immediately before sleep, as well as N3 and R in the first sleep cycle, were chosen for further analysis. Selected each segment consisted of 2 min from the onset of the respective sleep stage, free from artifacts. Various EEG indices reflecting traffic within and between cortices were investigated (**Figure 1C**). To minimize pathological and mathematical confounders in the calculated indices, we excluded electrodes located within seizure onset zones (SOZs)—clinically defined by an epileptologist (K.K.) based on ictal EEG findings—as well as those exhibiting occasional or frequent interictal epileptiform discharges (IEDs; > 1/min).

### Effective connectivity

For each electrode-to-electrode pair, transfer entropy (TE) was calculated as a proxy for information flow (effective connectivity) in the resting-state sleep-stage data. TE (*T_Y→X_*) is given by

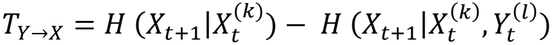

where *H* is the conditional entropy, *t* is the past state, and *t*+1 is the future state. *k* and *l* are the time-delay embedding dimension and the consecutive past time points used to predict the future, respectively. To prevent data-length bias when calculating transfer entropy, we standardized the duration of all epochs to 2 min, matching the length of the shortest recording across patients. First, the HGA power (75, 100, 125, and 150 Hz) was divided by the mean power in each frequency bin, averaged across the frequency domain, and normalized to 0–1 for each electrode. The number of bins (*h*) was determined for each electrode using the Freedman-Diaconis rule, and the mean *h* across electrodes was used for further analysis. *k* and *l* were set to 1. In the above equation, this setting was used to investigate whether the past 10 ms of *Y* helped reduce uncertainty about the present *X* over and above *X*’s own 10 ms past. Mean inbound and outbound TEs from nearby electrodes (Euclidean distance < 15 mm in MNI space) were compared between the IC and the others (non-IC). We restricted the analysis to nearby electrodes (< 15 mm) because our study focused on local modulation, and because HGA primarily reflects local neuronal population activity rather than long-range interactions (aside from minor propagation via white matter tracts). Furthermore, restricting the analysis to local pairs avoids spurious long-range correlations that can be artificially introduced by common average referencing (CAR). The robustness of the results was evaluated using two additional independent analyses: (1) comparisons across the number of activated tasks instead of between non-IC and IC, and (2) comparisons using a time lag of 4 steps (i.e., 40 ms prior; with embedding dimensions fixed at 1) rather than 1 step (10 ms prior). The latter analysis was conducted to avoid potential autocorrelation artifacts caused by overlapping signal windows when computing TE at lags of 1, 2, or 3 steps (as the Fourier transform window was set to 40 ms and shifted by 10 ms).

### Delta (δ) power

Whether delta power modulation is dependent on multimodality during wakefulness was investigated in slow-wave and REM sleep (IC vs. non-IC). In this study, sleep-modulated changes in power between 0.2 and 2.0 Hz were calculated from resting-state sleep EEG data, with the Fourier transform window set to 5000 ms and no overlap. The relative changes were then compared between IC and non-IC in N3 and R.

### Phase-amplitude coupling (PAC)

PAC was also calculated to compare IC and non-IC, considering the phase of delta waves and the amplitude of HGA during N3. The concept of PAC has been described previously. The lower slow-wave frequency range was divided into five bins (0–2 Hz), and the fast-activity frequency was divided into five bins (70–150 Hz). The PAC was calculated for each pair of slow-wave (the bin including 0 Hz was discarded because all data were recorded with a bandpass filter of 0.016 Hz in the lower range) and fast-activity frequency bins using the Hilbert transform. For each electrode, the pair showing the highest PAC values and the corresponding δ phase out of 4×5 pairs was used for further analysis.

### Statistics

To evaluate differences in EEG indices (local inbound/outbound TE, δ power, and PAC values) between [non-IC and IC/W, N3, and R] without assuming a normal data distribution, a non-parametric permutation test based on a linear mixed-effects model (LMM) was performed in MATLAB. First, an LMM (“fitlme”) was constructed to calculate the observed *F*-statistic for the main effect of interest. The EEG index [TE, δ power, and PAC value] was defined as the dependent variable, [region/vigilant state, or inbound vs. outbound for TE] as the fixed effect, and random intercepts were specified for both ‘Patient ID’ and ‘Unique Electrode ID’ (nested within patients) to control for inter-individual variability and electrode-specific characteristics. Second, to derive a non-parametric *p*-value, a within-subject permutation procedure was executed with 5,000 iterations. In each iteration, the [non-IC vs. IC/vigilant state, or inbound vs. outbound for TE] labels were randomly shuffled within each patient. This within-subject shuffling preserved the original hierarchical dependencies and unbalanced electrode structure of the dataset while disrupting the true effect of the condition. The LMM was refitted using the shuffled data to generate a null distribution for the *F*-statistic. The empirical *p*-value (*p_perm_*) was calculated as the proportion of permutations in which the shuffled *F*-statistic was greater than or equal to the observed *F*-statistic (*F_obs_*).

For the PAC phase, we implemented a linearized circular mixed-effects model framework to address the circular nature of the dependent variable. First, each electrode’s maximum PAC phase angle was decomposed into orthogonal Cartesian coordinates (sine and cosine components). To determine whether the overall phase distribution differed significantly between the two groups [IC status], the fixed-effect coefficients from the independent sine and cosine LMMs were combined into a bivariate vector, and the corresponding error variances were extracted from the model-derived coefficient covariance matrices. The joint parametric Wald statistic was computed. The observed value (*Wald_obs_*) was compared with the shuffled Wald statistic (5,000 iterations) by calculating the empirical P-value (*p_perm_*). Note that each *p_perm_* was derived empirically rather than asymptotically based on an *F* distribution or a chi-squared distribution (Wald statistic with two degrees of freedom).

The statistical significance threshold was set at *p_perm_* < 0.05. Finally, multiple comparisons were adjusted using false discovery rate correction (*q_FDR_*) in each comparison set. The observed fixed-effects coefficients (*β_obs_*) corresponding to *F_obs_*, as well as *β_sin obs_* and *β_cos obs_* corresponding to *Wald_obs_*, are also reported.

During the preparation of this work, the authors used Gemini for English editing. The authors reviewed and edited the output as needed and take full responsibility for the content of the published article.

## Author contributions

K.U. contributed the conception or design of the work, the acquisition, analysis, interpretation of data, and have drafted the work. M.M. contributed to the creation of new software used in the work. R.H., T.T., and T.H. contributed to the analysis of data. A.S., T.N., K.K., J.T., T.H., M.S., T.Kikuchi, T.Kunieda, Y.A., A.I., M.N., and R.M. contributed to the acquisition of data.

## Data and code availability

The processed source data underlying all statistical analyses, along with our main signal-processing and statistical analysis codes were provided as Supplemental Files for editorial and peer review. The other data that support the findings of this study and analysis codes are available from the corresponding author upon reasonable request.

## Acknowledgments

We greatly acknowledge Hiroki Masui and Professor Toshio Aoyagi (Graduate School of Informatics, Kyoto University) for their assistance in developing the MATLAB scripts for the transfer entropy calculations, and Professor Takao Namiki (Faculty of Science, Hokkaido University), for data interpretation from the viewpoint of mathematics. This work is supported by JSPS KAKENHI # JP23K14775, ISHIZUE 2026 of Kyoto University to K.U., AMED JP25wm0625325 to R.M.

## List of material contained in the Supplementary Material

Figures S1 to S4

Tables S1 to S8

