## Supplementary Material for "Sleep dynamically switches local information processing at human multimodal cortical crossroads"


Kiyohide Usami *et al.*

*Corresponding author. Email: ukiyo@kuhp.kyoto-u.ac.jp


**This PDF file includes:**

Figures S1 to S4
Tables S1 to S8

**Table S1. Patient Profiles**

| Pt # | Age, gender, handedness | Epilepsy classification | Etiology, Pathology | Antiseizure medication | Implantation, side | # of analyzed electrodes / all electrodes |
| --- | --- | --- | --- | --- | --- | --- |
| **1** | 29, M, L | L-TLE | HS, FCD 3A | CLB, PHT, ZNS | SDG, L | 78 / 102 |
| **2** | 34, M, R | R-TLE+PLE | traumatic injury, HS | CBZ, LEV, TPM, ZNS | SDG, R | 53 / 82 |
| **3** | 41, F, R | L-TLE | FCD 1A | CBZ, TPM, PHT | SDG, L | 37 / 50 |
| **4** | 27, F, R | R-TLE | FCD 1A | CLB, LEV, fPHT | SDG, R | 32 / 54 |
| **5** | 38, M, L | R-TLE | HS, FCD3A | CBZ, CLB, VPA | SDG, R | 58 / 89 |
| **6** | 21, M, R | L-TLE | HS, FCD3A | CLB, LEV | SDG, L | 63 / 82 |
| **7** | 34, M, R | L-TLE | HS, FCD3A | CBZ, LTG | SDG, L | 84 / 102 |
| **8** | 23, F, L | L-PLE | FCD 2B | CBZ, CLB, LEV | SDG, L | 45 / 84 |
| **9** | 18, F, R | L-TLE | FCD | CLB, LEV, VPA | SEEG, L | 50 / 88 |
| **10** | 14, F, R | L-TLE | HS, FCD3A | LCM | SEEG, L | 52 / 108 |
| **11** | 52, F, R | R-FLE | unknown | CBZ, CZP, LTG | SEEG, R&L | 59 / 121 |

**Abbreviations** FLE: frontal lobe epilepsy, TLE: temporal lobe epilepsy, PLE: parietal lobe epilepsy, HS: hippocampal sclerosis, FCD: focal cortical dysplasia. CBZ: carbamazepine, CZP: clonazepam, CLB: clobazam, fPHT: fosphenytoin, LCM: lacosamide, LEV: levetiracetam, LTG: lamotrigine, PHT: phenytoin, TPM: topiramate, VPA, valproic acid, ZNS: zonisamide. SDG: subdural grids, SEEG: stereotactic EEG.

*FCD classification is according to Blumcke’s criteria published in Epilepsia, 2011.

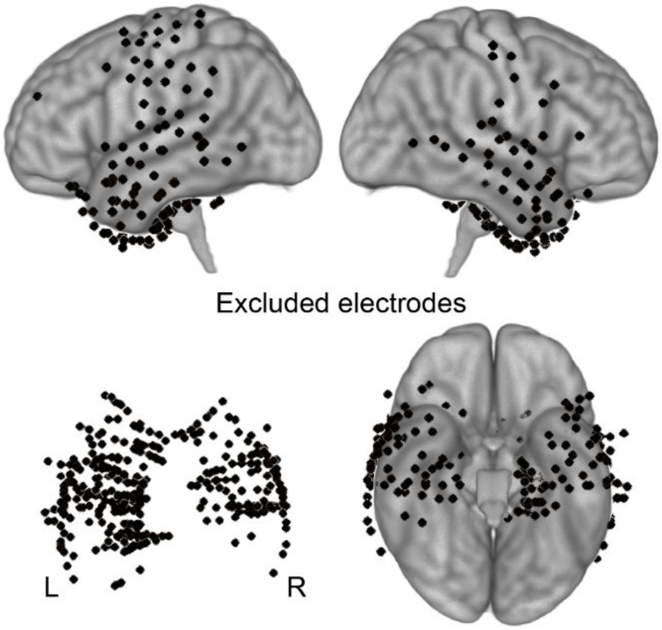


**Figure S1  The distribution of electrodes excluded for analysis**

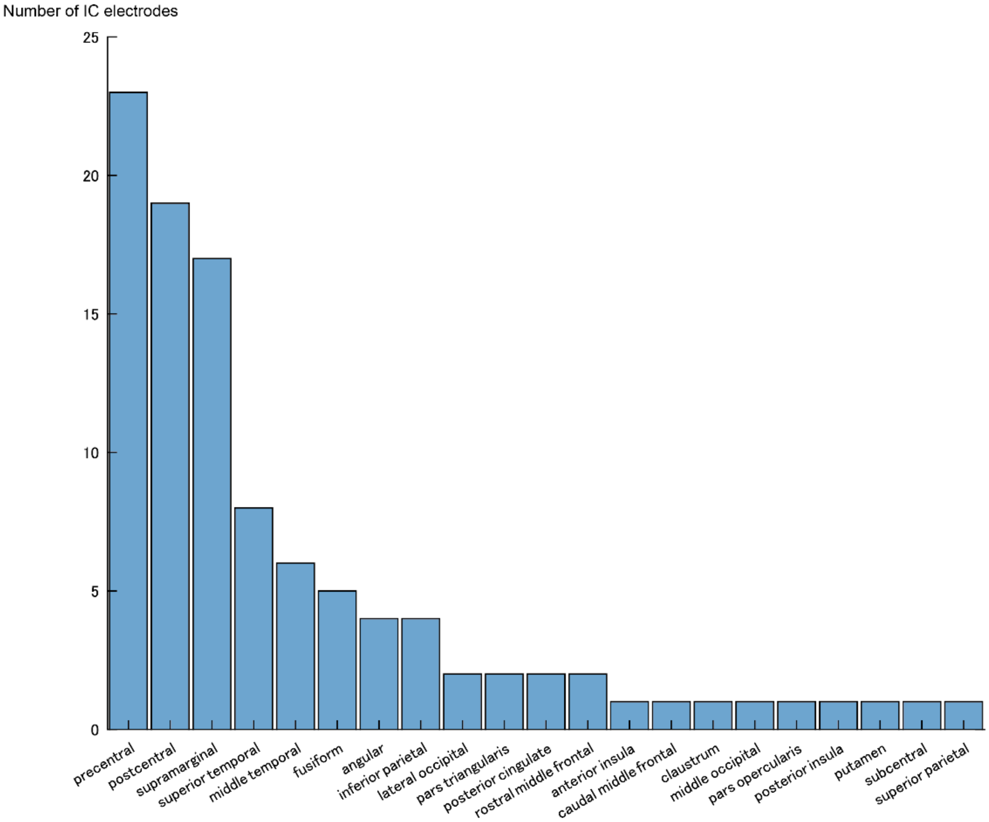


**Figure S2  IC locations across patients (n = 89)**

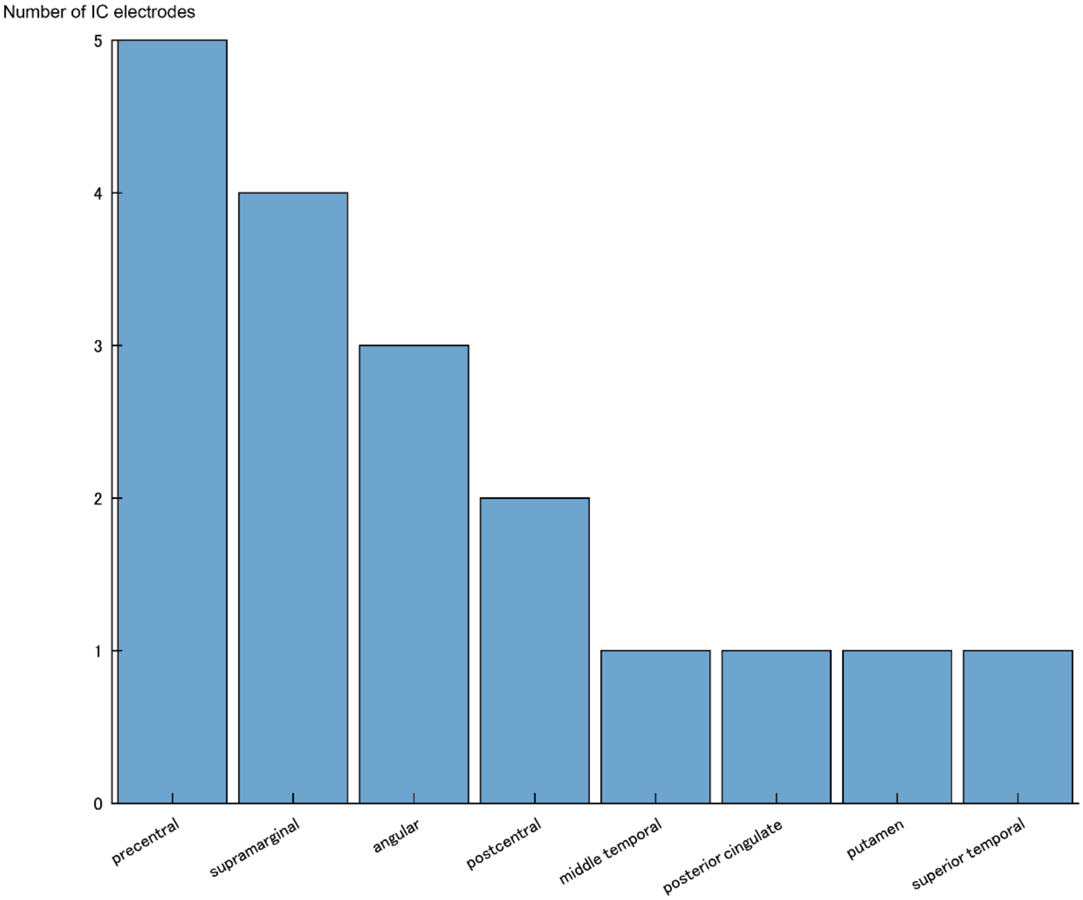


**Figure S3  IC locations across patients (activation by all three tasks, n = 17)**

**Table S2  Statistical results for Transfer entropy (TE) between inbound and outbound**

| | | Comparison | $\beta_{obs}$ | $F_{obs}$ | $p_{perm}$ | $q_{FDR}$ |
|---|---|---|---|---|---|---|
| Non-IC | W | inbound vs. outbound | 0.0022 | 0.2987 | 0.5956 | 0.5956 |
| | N3 | inbound vs. outbound | 0.0023 | 0.4368 | 0.5062 | 0.5956 |
| | R | inbound vs. outbound | -0.0090 | 3.0791 | 0.0746 | 0.4476 |
| IC | W | inbound vs. outbound | -0.0190 | 0.4412 | 0.5334 | 0.5956 |
| | N3 | inbound vs. outbound | -0.0120 | 0.4753 | 0.4808 | 0.5956 |
| | R | inbound vs. outbound | -0.0140 | 0.3744 | 0.5502 | 0.5956 |

**Table S3  Statistical results for Transfer entropy (TE)**

| | | Comparison | $\beta_{obs}$ | $F_{obs}$ | $p_{perm}$ | $q_{FDR}$ |
|---|---|---|---|---|---|---|
| W | inbound | Non-IC vs. IC | 0.2024 | 31.9354 | 0 | 0 |
| | outbound | Non-IC vs. IC | 0.1800 | 34.1411 | 0 | 0 |
| N3 | inbound | Non-IC vs. IC | 0.0741 | 6.6551 | 0.0101 | 0.0202 |
| | outbound | Non-IC vs. IC | 0.0564 | 5.1180 | 0.0378 | 0.0567 |
| R | inbound | Non-IC vs. IC | 0.0234 | 0.2474 | 0.6248 | 0.7390 |
| | outbound | Non-IC vs. IC | 0.0143 | 0.1205 | 0.7390 | 0.7390 |
| Non-IC | inbound | W vs. N3 | -0.0091 | 0.3431 | 0.5558 | 0.5558 |
| | | N3 vs. R | 0.3739 | 271.1489 | 0 | 0 |
| | | W vs. R | 0.1824 | 230.2230 | 0 | 0 |
| | outbound | W vs. N3 | 0.0089 | 0.4187 | 0.5224 | 0.5558 |
| | | N3 vs. R | 0.3652 | 308.3180 | 0 | 0 |
| | | W vs. R | 0.1768 | 268.3024 | 0 | 0 |
| IC | inbound | W vs. N3 | -0.1289 | 9.1359 | 0.0026 | 0.0039 |
| | | N3 vs. R | 0.2122 | 18.2464 | 0 | 0 |
| | | W vs. R | 0.0416 | 2.2624 | 0.1346 | 0.1615 |
| | outbound | W vs. N3 | -0.1220 | 11.0356 | 0.0006 | 0.0010 |
| | | N3 vs. R | 0.2103 | 22.5909 | 0 | 0 |
| | | W vs. R | 0.0441 | 3.3475 | 0.0678 | 0.0904 |

**Table S4  Statistical results for Transfer entropy (TE) dependent on the number of activated tasks**

| | | Comparison | $\beta_{obs}$ | $F_{obs}$ | $p_{perm}$ | $q_{FDR}$ |
|---|---|---|---|---|---|---|
| Inbound | W | 0 vs. 1 | 0.0437 | 2.7072 | 0.0948 | 0.1896 |
| | | 0 vs. 2 | 0.2095 | 25.6715 | 0 | 0 |
| | | 0 vs. 3 | 0.4545 | 45.7624 | 0 | 0 |
| | N3 | 0 vs. 1 | 0.0185 | 0.6912 | 0.4156 | 0.5343 |
| | | 0 vs. 2 | 0.0728 | 4.4485 | 0.0530 | 0.1193 |
| | | 0 vs. 3 | 0.1524 | 6.1141 | 0.0352 | 0.1085 |
| | R | 0 vs. 1 | 0.0362 | 0.9127 | 0.3458 | 0.4788 |
| | | 0 vs. 2 | 0.0132 | 0.0606 | 0.8084 | 0.9095 |
| | | 0 vs. 3 | 0.0293 | 0.0894 | 0.7740 | 0.9095 |
| Outbound | W | 0 vs. 1 | 0.0482 | 4.3631 | 0.0422 | 0.1085 |
| | | 0 vs. 2 | 0.1852 | 28.2723 | 0 | 0 |
| | | 0 vs. 3 | 0.4069 | 50.9548 | 0 | 0 |
| | N3 | 0 vs. 1 | 0.2179 | 1.2609 | 0.2654 | 0.4343 |
| | | 0 vs. 2 | 0.0521 | 3.1402 | 0.1092 | 0.1966 |
| | | 0 vs. 3 | 0.1220 | 5.5009 | 0.0406 | 0.1085 |
| | R | 0 vs. 1 | 0.0326 | 0.9484 | 0.3392 | 0.4788 |
| | | 0 vs. 2 | 0.0055 | 0.0133 | 0.9106 | 0.9106 |
| | | 0 vs. 3 | -0.0139 | 0.0256 | 0.8808 | 0.9106 |

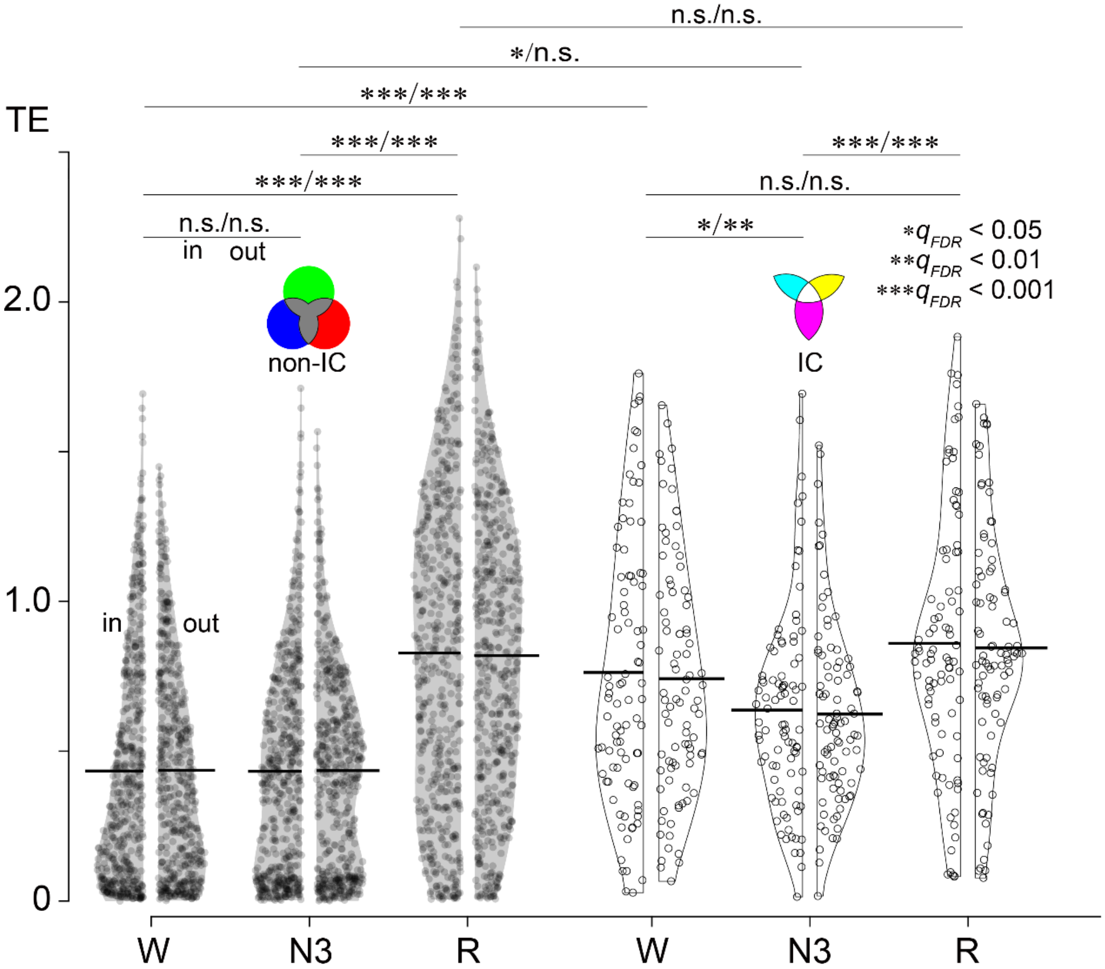


**Figure S4  Dynamic change of local TE across sleep stages**
The same analysis as done in Figure 3A was performed using a single past time point at a lag of 4 steps (40 ms prior, non-overlapped window) instead of 1 step (10 ms prior).

**Table S5  Statistical results for Transfer entropy (TE) (a lag of 4 steps)**

| | | Comparison | $\beta_{obs}$ | $F_{obs}$ | $p_{perm}$ | $q_{FDR}$ |
|---|---|---|---|---|---|---|
| W | inbound | Non-IC vs. IC | 0.2162 | 31.2829 | 0 | 0 |
| | outbound | Non-IC vs. IC | 0.1912 | 33.1121 | 0 | 0 |
| N3 | inbound | Non-IC vs. IC | 0.0786 | 6.5122 | 0.0192 | 0.0384 |
| | outbound | Non-IC vs. IC | 0.0598 | 4.9847 | 0.0404 | 0.0606 |
| R | inbound | Non-IC vs. IC | 0.0284 | 0.3185 | 0.5748 | 0.6898 |
| | outbound | Non-IC vs. IC | 0.0176 | 0.1585 | 0.7034 | 0.7034 |
| Non-IC | inbound | W vs. N3 | -0.0008 | 0.0025 | 0.9592 | 0.9592 |
| | | N3 vs. R | 0.3949 | 260.8923 | 0 | 0 |
| | | W vs. R | 0.1970 | 233.0087 | 0 | 0 |
| | outbound | W vs. N3 | -0.0011 | 0.0050 | 0.9452 | 0.9592 |
| | | N3 vs. R | 0.3835 | 297.8331 | 0 | 0 |
| | | W vs. R | 0.1912 | 272.1574 | 0 | 0 |
| IC | inbound | W vs. N3 | -0.1255 | 7.4594 | 0.0076 | 0.0114 |
| | | N3 vs. R | 0.2227 | 17.2351 | 0.0002 | 0.0004 |
| | | W vs. R | 0.0486 | 2.6579 | 0.1072 | 0.1286 |
| | outbound | W vs. N3 | -0.1181 | 9.0868 | 0.0030 | 0.0051 |
| | | N3 vs. R | 0.2208 | 21.3701 | 0 | 0 |
| | | W vs. R | 0.0513 | 3.9171 | 0.0482 | 0.0643 |

**Table S6 Statistical results for δ power modulation**

| | Comparison | $\beta_{obs}$ | $F_{obs}$ | $p_{perm}$ | $q_{FDR}$ |
|---|---|---|---|---|---|
| N3/W | Non-IC vs. IC | 0.0984 | 10.9472 | 0.0018 | 0.0036 |
| R/W | Non-IC vs. IC | 0.1277 | 19.2462 | 0 | 0 |

**Table S7 Statistical results for PAC values**

| | Comparison | $\beta_{obs}$ | $F_{obs}$ | $p_{perm}$ | $q_{FDR}$ |
|---|---|---|---|---|---|
| W | Non-IC vs. IC | -0.0050 | 5.1976 | 0.0206 | 0.0618 |
| N3 | Non-IC vs. IC | -0.0087 | 3.9126 | 0.0444 | 0.0666 |
| R | Non-IC vs. IC | -0.0014 | 0.4569 | 0.5238 | 0.5238 |
| Non-IC | W vs. N3 | 0.0373 | 578.0349 | 0 | 0 |
| | N3 vs. R | -0.0394 | 504.5741 | 0 | 0 |
| | W vs. R | -0.0011 | 5.1755 | 0.0192 | 0.0230 |
| IC | W vs. N3 | 0.0353 | 90.6578 | 0 | 0 |
| | N3 vs. R | -0.0303 | 57.5646 | 0 | 0 |
| | W vs. R | 0.0025 | 4.7829 | 0.0322 | 0.0322 |

**Table S8 Statistical results for PAC phases**

| | Comparison | $\beta_{sin\ obs}$ | $\beta_{cos\ obs}$ | $Wald_{obs}$ | $p_{perm}$ | $q_{FDR}$ |
|---|---|---|---|---|---|---|
| W | Non-IC vs. IC | 0.0039 | 0.0942 | 1.2717 | 0.5199 | 0.5199 |
| N3 | Non-IC vs. IC | -0.0909 | 0.0950 | 4.0218 | 0.1534 | 0.2301 |
| R | Non-IC vs. IC | 0.0941 | 0.1296 | 4.0707 | 0.1448 | 0.2301 |
